# iSOV: an out-of-core format and viewer for cross-platform inspection of cell segmentation in high-resolution spatial transcriptomics

**DOI:** 10.64898/2026.12.21.775700

**Authors:** Zhou-Geng Xu, Guihui Qin, Jianing Gao, Shipeng Guo

**Author notes:** Correspondence: Jianing Gao,; Shipeng Guo,.

## Abstract

Cell segmentation assigns transcripts to individual cells, so errors at this stage propagate into downstream analyses of cell state. Direct inspection of native-resolution expression alongside stain images and cell outlines is a straightforward way to spot these artefacts, yet remains difficult in practice because platforms use incompatible file formats, individual chips can contain hundreds of millions of expression records and existing viewers are often tied to a single platform. Here we present iSOV, an out-of-core, cross-platform file format, desktop viewer and command-line interface for inspecting cell outlines against native-resolution expression and stain images. iSOV stores native-resolution records in standard HDF5, sorted by gene and then along a space-filling curve, allowing any gene within a spatial quadtree node to be read as a single contiguous range and aggregated on the fly at coarser zoom levels. On simulated 1 cm^2^ chips containing 31–958 million expression records, expression-only import used 0.60–0.62 GB of peak memory (0.82 GB when importing a 20,000 × 20,000 stain image and one million outlines alongside 303 million records), and the viewer rendered its initial complete view of the 303-million-record chip in 92 ms using 0.19–0.23 GB of working memory. On a 7.876 GB real Stereo-seq GEF dataset (143.7 million records), iSOV completed import in 22.12 s with 399.7 MB of working memory, producing a 0.372 GB file in which all 48 indexed region queries matched a direct GEF reader. A companion command-line tool exposes the same indexed access with structured JSON output for scripted workflows and automated agents. Across both simulated and vendor datasets, these benchmarks confirm exact count preservation and bounded out-of-core memory usage for interactive visual quality control.

## Introduction

High-resolution spatial transcriptomics now measures gene expression at or below cellular scale (Moses & Pachter, 2022; Bressan et al., 2023), either by sequencing on spatially barcoded arrays, including Stereo-seq (Chen et al., 2022), Visium HD (Oliveira et al., 2025), Slide-seqV2 (Stickels et al., 2021), Seq-Scope (Cho et al., 2021) and Open-ST (Schott et al., 2024), or by in situ single-molecule imaging, such as Xenium (Janesick et al., 2023), MERFISH (Chen et al., 2015), seqFISH+ (Eng et al., 2019) and CosMx SMI (He et al., 2022). Because these assays record transcripts or capture units rather than cells directly, cell boundaries must be inferred post hoc by segmenting a stain image (Stringer et al., 2021; Schmidt et al., 2018; Greenwald et al., 2022), the transcripts themselves or both (Petukhov et al., 2022; Jones et al., 2025; Littman et al., 2021; He et al., 2021; Defard et al., 2024; Jin et al., 2025), or by aggregating small capture units into cellular masks (Polański et al., 2024; Chen et al., 2023).

Segmentation errors are frequent and strongly affect downstream interpretation. A re-analysis of multiple tissues and imaging platforms showed that misassigned transcripts confound most analyses of cellular state, including differential expression and ligand–receptor interactions, and often dominate the resulting signal (Mitchel et al., 2026). Recent cross-platform benchmarks and quality-assessment studies likewise demonstrate that segmentation choices substantially alter cell-type assignment (Martínez-de-Morentin et al., 2026; Marco Salas et al., 2025), with whole-cell masks frequently drawing small, RNA-poor populations such as T and NK cells towards the transcriptional profiles of larger neighbours (Elgart & Loscalzo, 2026). Statistical methods can mitigate transcript misassignment (Mitchel et al., 2026; Yang et al., 2025; Ergen & Yosef, 2026), flag vertical three-dimensional signal overlaps (Tiesmeyer et al., 2026) or bypass segmentation for specific analyses (Park et al., 2021), but they do not reveal where individual outlines fail or why.

Many such failures are readily apparent on visual inspection. A compact cluster of *CD3D* and *TRAC* signal over a small unsegmented nucleus points to a missed T cell, whereas the same cluster enclosed inside a large *EPCAM*-positive outline indicates a merge between two cells. Assessing these errors requires overlaying three layers in a shared coordinate system: native-resolution expression, the stain image and the cell outlines.

Existing tools address parts of this problem, each built around a different primary goal. In practice, however, few tools simultaneously support array-based and imaging-based assays, keep local viewport queries independent of total chip size, and allow direct visual inspection without programming. Vendor viewers such as Xenium Explorer and StereoMap provide interactive displays of outlines and expression, but remain tied to their own platforms. SpatialData defines a multiplatform format with lazy loading for general spatial omics analysis (Marconato et al., 2025), and Sopa builds on it to process image-based assays across vendors (Blampey et al., 2024), alongside established analysis frameworks such as Squidpy (Palla et al., 2022) and Giotto (Dries et al., 2021); these ecosystems are organised around programmatic analysis pipelines rather than standalone visual review. TissUUmaps 3 (Pielawski et al., 2023) and Vitessce (Keller et al., 2025) (which builds on multiscale web rendering via Viv (Manz et al., 2022)) support large-scale interactive visualisation in the browser, whereas digital pathology platforms such as QuPath (Bankhead et al., 2017) (extended for spatial transcriptomics by QuST (Huang et al., 2025)) and native desktop viewers such as Odon (Coulton & McGranahan, 2026) focus primarily on whole-slide and multiplexed imaging workflows backed by cloud-optimised imaging standards such as OME-NGFF and OME-Zarr (Moore et al., 2021; Moore et al., 2023). Consequently, a lightweight, cross-platform tool dedicated to inspecting cell outlines against native-resolution expression and stain images across both array- and imaging-based spatial transcriptomics remains lacking.

Here we introduce iSOV (Integrative Spatial Omics Viewer), an out-of-core file format, native desktop viewer and structured command-line interface designed for cross-platform inspection of cell segmentation. Its scope is intentionally narrow: iSOV does not perform segmentation, edit boundaries, reassign transcripts or compute automated quality scores. Instead, it co-registers unaltered native-resolution expression, stain images and cell outlines for fast interactive review and scripted pre-screening.

## Results

### One file for all platforms

To decouple visual inspection from platform-specific file conventions, iSOV imports each sample into a single standard HDF5 file (Folk et al., 2011) (Fig. 1a; format details in Methods). Importers read Stereo-seq GEM and GEF files, Visium HD output folders, matrix-and-position folders such as those of BMK S3000, and transcript tables such as those of Xenium. Stain images and cell outlines can be imported at the same time or added later from label or binary masks, GeoJSON, cellbin GEF files or vertex tables, allowing outlines produced by different segmentation methods to be overlaid on the same sample.

**Figure 1.**
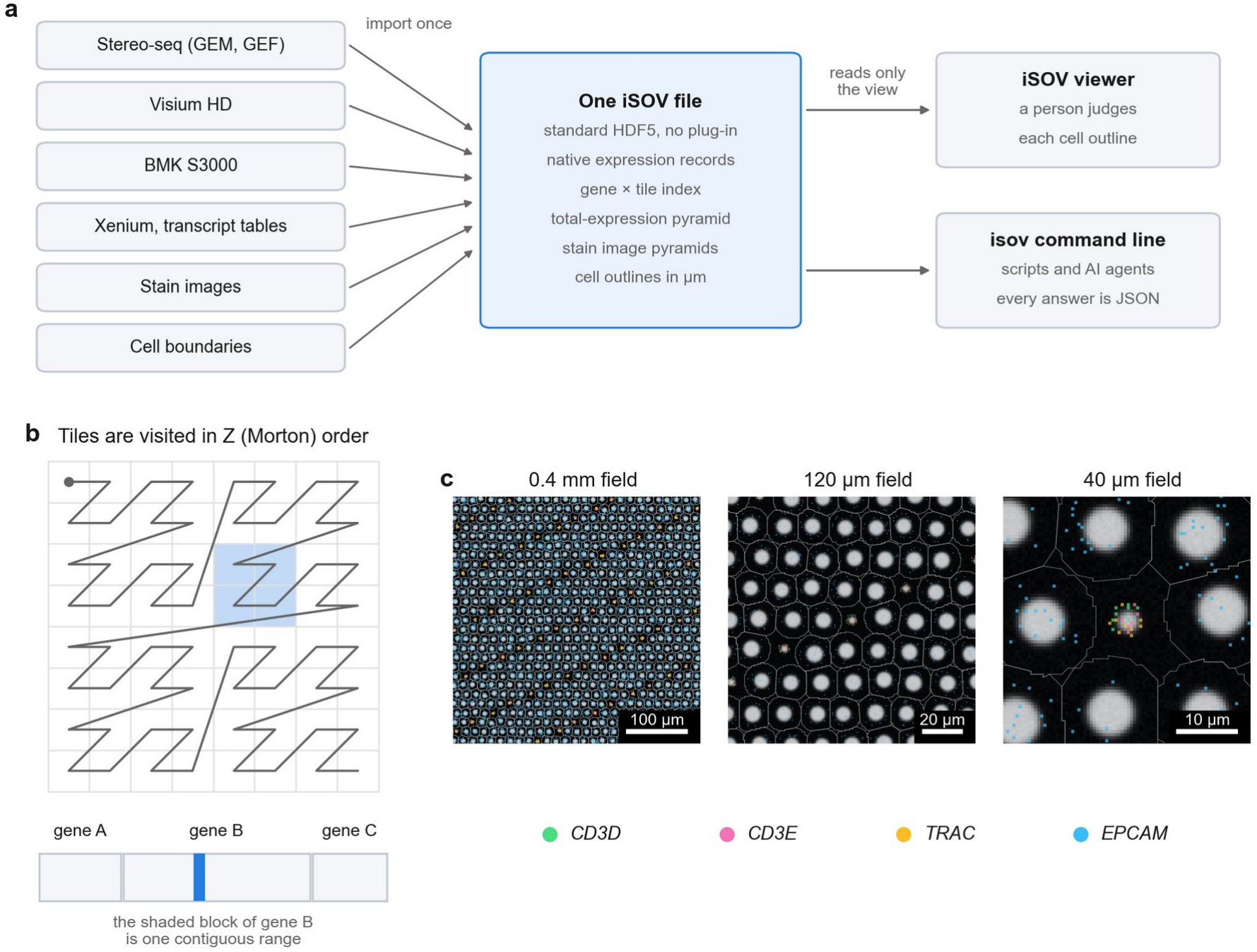
iSOV format. **a**, Platform-specific outputs are imported once into a single HDF5 file, which the viewer and command-line tool read directly from disk. **b**, Expression records are sorted by gene, then by the Z (Morton) order of 256 × 256 tiles, then by in-tile position. Tiles inside any quadtree node (shaded) are consecutive, so the records of one gene in that node form a single contiguous range. **c**, The same field at three zoom levels, rendered by the command-line tool from a simulated Stereo-seq sample. Grey, nuclear stain; white lines, supplied cell outlines.

Once imported, all layers share a single coordinate system in micrometres, so downstream viewing and querying are independent of the originating platform. Expression is retained at native resolution on an integer lattice together with metadata describing the size and shape of each capture unit; for example, a 2 µm square holding three transcripts is rendered as a square bin rather than as three point coordinates.

### Reading any gene window as one contiguous range

Interactive segmentation inspection requires both whole-slide views of individual genes and rapid queries over small cellular windows. Sorting records by gene alone supports whole-slide reads but requires full-gene scans for local queries, whereas spatial sorting alone scatters each gene across the file. To serve both access patterns from a single copy of the data, iSOV sorts expression records first by gene, then by the Morton code (Morton, 1966) of their tile, and finally by position within the tile (Fig. 1b). Because tiles belonging to any quadtree node are consecutive in Morton order, the records for a given gene inside any spatial node (from a single tile up to the whole slide) form one contiguous range, located by two binary searches in a compact gene-by-tile index.

Rather than duplicating per-gene pyramids on disk, iSOV aggregates coarser zoom levels on the fly during reads; only total expression across all genes (which cannot be indexed per gene) and stain images are stored as pyramids. The viewer requests only tiles intersecting the current viewport, reads them on background threads and caps its cache at 256 MB. Avoiding full-gene scans keeps local query cost bounded even for abundant genes, as tested directly against a gene-sorted vendor format below.

### The same scene on four platforms

To verify that the importers preserve expression and spatial data, we simulated a tissue containing small T cells interspersed among large epithelial cells and wrote it in the native file formats of four platforms using independent Python libraries. After import, every record matched the simulated ground truth, with coordinates from irregular arrays and molecule tables rounded to the 0.1 µm lattice. An independent reader implemented solely from the format specification returned identical values (Table 1).

**Table 1.** Import of simulated data in vendor formats. Molecule counts equal the applicable ground truth in every case. Record counts are the number of distinct gene-position entries after quantisation and aggregation. Xenium transcripts below Q20 are removed on import, as intended.

| **Input** | **Records** | **Molecules** | **Cells** | **Outline check** |
|---|---|---|---|---|
| Stereo-seq GEM + mask | 153,758 | 154,737 | 1,455 | 98.4% of mask pixels agree |
| Stereo-seq GEF + cellbin GEF | 153,758 | 154,737 | 1,455 | centres within 0.34 µm |
| Visium HD + GeoJSON | 141,882 | 154,737 | 1,455 | centres within 0.01 µm |
| BMK S3000 | 127,552 | 154,737 | – | – |
| Xenium + vertex table | 139,247 | 139,276 | 1,455 | centres within 0.01 µm |

Using the same simulated scene, we examined how common segmentation failures appear when expression, stain and outline layers share a single coordinate system. Where the supplied segmentation omitted T cells, the missing cells remained visible across all four platform representations despite capture units ranging from single molecules to 2.5 µm spots (Fig. 2a–d). Other error modes produced distinct patterns on the Stereo-seq representation (Fig. 2e–h): absorption of a T cell into a neighbouring epithelial cell placed two nuclei and mixed lineage markers within a single outline (Fig. 2f); merging of two epithelial cells left the marker profile consistent while enclosing two nuclei in the stain image (Fig. 2g); and a systematic spatial shift displaced both transcript clusters and nuclei uniformly relative to their outlines across the field (Fig. 2h). Resolving these cases required both modalities together, as the epithelial merge was identifiable only from nuclear staining whereas the absorbed T cell required lineage markers.

**Figure 2.**
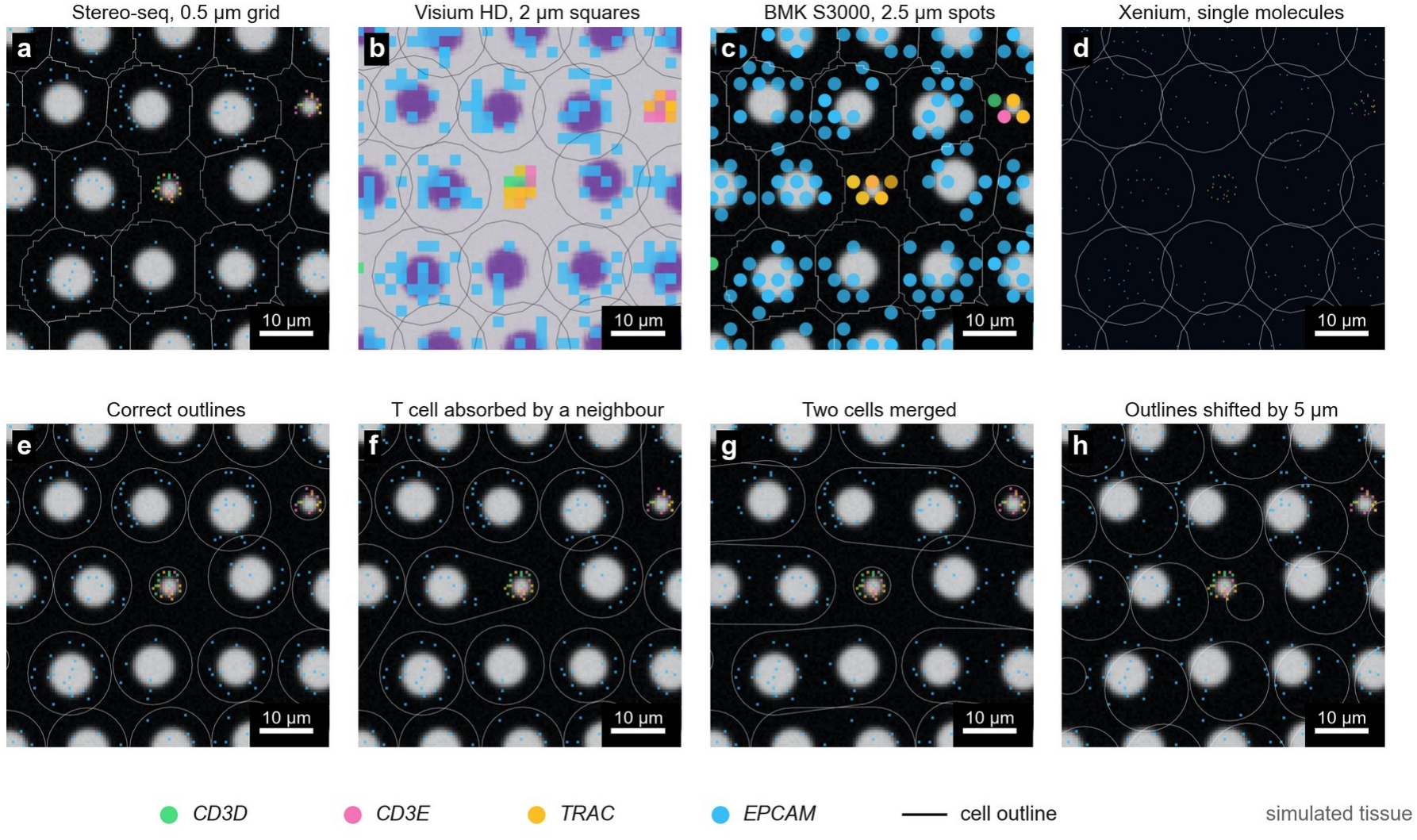
Visual evidence of simulated segmentation errors. All panels show the same 60 × 60 µm field of one simulated tissue, drawn by the command-line tool. **a–d**, The scene as measured by four platforms, with outlines that omit the T cells. **e–h**, Four sets of outlines on the Stereo-seq data: correct (**e**), T cell absorbed by the nearest epithelial cell (**f**), pairs of epithelial cells merged (**g**) and all outlines shifted by 5 µm (**h**).

### Memory and speed at chip scale

We measured performance on simulated Stereo-seq chips of 20,000 × 20,000 positions with 25,000 genes and 31–958 million records on an Apple M6 workstation with 24 GB of memory. All timings were collected with warm operating-system file caches and therefore exclude cold-disk latency.

Across chip sizes, peak memory during expression-only import remained bounded at 0.60 GB for 31 million records and 0.62 GB for 958 million (Fig. 3a), while import time scaled with record count from 1.8 s to 35.3 s (Fig. 3b). Importing a full multi-layer chip (303 million expression records, a 20,000 × 20,000 pixel stain image and one million outlines) required 0.82 GB of peak memory and 21.0 s, producing a 1.39 GB file.

**Figure 3.**
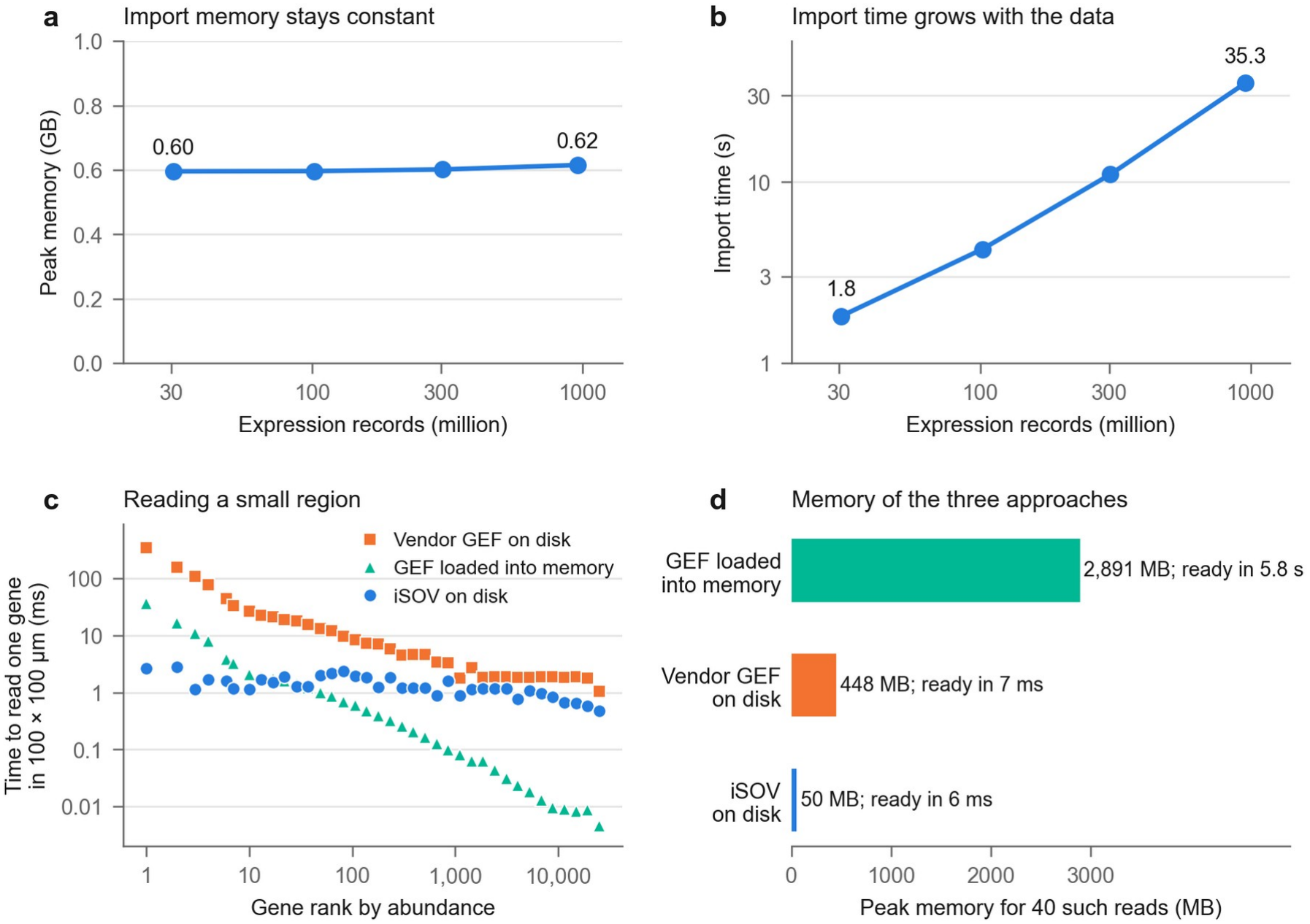
Memory and speed on simulated chips. **a,b**, Peak memory and time for importing expression from GEF (medians of three runs). **c**, Time to read one gene in a 100 × 100 µm window at 303 million records, for 37 unique genes from the most to the least abundant. **d**, Peak memory of the process that made these 37 reads, and the time before the first read was possible. In **c** and **d**, all approaches used h5py, and the GEF file was written with the same chunk size as iSOV (65,536 records).

Interactive reading and rendering also remained bounded at chip scale. Opening an iSOV file took a median of 3 ms across all tested chip sizes. At 303 million records, reading a single gene over the entire slide took a median of 3.7 ms for the ten most abundant genes and 0.3 ms for 100 genes sampled across the remaining abundance range; the slowest read, a gene with 20 million records, took 44 ms. In the desktop viewer, the initial complete frame displaying three genes, stain and outlines appeared 92 ms after start-up at whole-slide scale and 59 ms for a 90 µm field (medians of three runs), with peak working memory of 0.19–0.23 GB. During scripted panning and zooming across previously unvisited regions, the viewer maintained the 60 Hz display refresh rate (60 frames per second) without dropped refreshes across three runs, and reached 240–300 frames per second with vertical synchronisation disabled.

To separate the effect of the file layout from viewer implementation, we queried 100 × 100 µm windows for 37 unique genes using the same Python library across iSOV, the vendor GEF file, and the GEF file preloaded into memory. The 37 genes were drawn from 40 logarithmic abundance-rank targets after removing duplicate integer ranks, and all three readers returned identical counts. Because GEF is sorted by gene without spatial indexing, reading a local window still requires scanning the entire gene. Across the 37 genes, iSOV required a median of 1.2 ms (maximum 2.8 ms), compared with a median of 5.8 ms (maximum 343 ms) for direct GEF reads (Fig. 3c). The Morton-ordered layout thus conferred its main speedup on abundant genes in local windows, whereas differences were minor for rare genes whose records fit into one or two compressed chunks in either format. Preloading the GEF file into memory made queries of rarer genes faster than iSOV, at the cost of a 5.8 s initial load time and 2.9 GB of memory versus 50 MB for iSOV (Fig. 3d).

### Interactive viewer and structured command-line interface

The iSOV desktop viewer (Fig. 4) opens raw vendor datasets via an import dialog that detects the originating platform automatically, removing the need for command-line steps. Users can enter one or more genes and navigate continuously between whole-slide and single-cell views. Holding the space bar temporarily hides cell outlines so that transcript and stain signals can be assessed unobstructed, hovering over a cell highlights its boundary and displays its identifier, and the active aggregation bin size is shown on screen whenever expression is binned for display.

**Figure 4.**
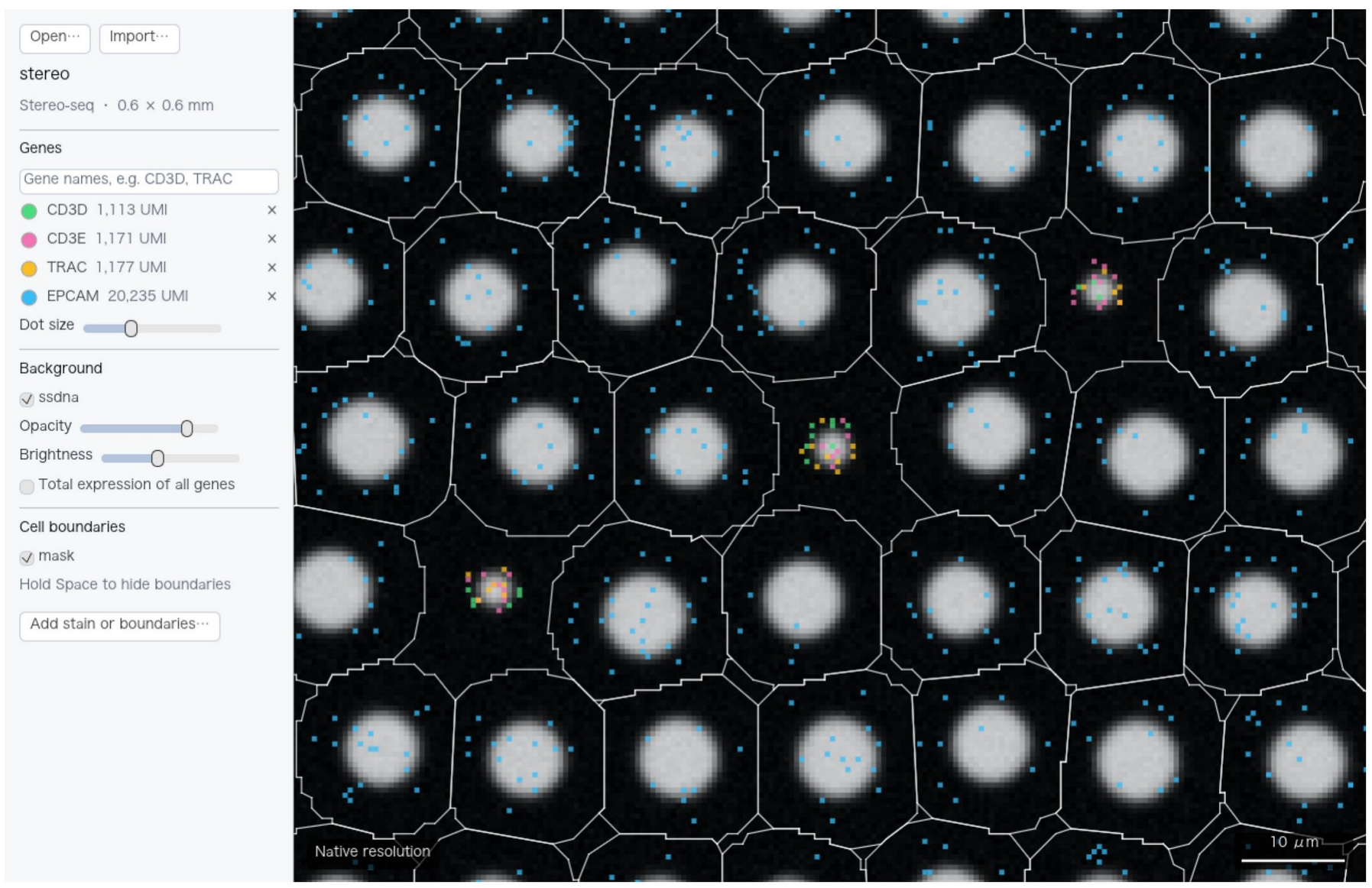
The iSOV viewer. T cell markers (*CD3D*, *CD3E*, *TRAC*) form clusters around three small nuclei that have no outline. Simulated Stereo-seq data.

Alongside the desktop viewer, the companion command-line tool isov exposes the same import, query and rendering operations for scripted pipelines and automated agents. Each command emits a single JSON object, writes progress and errors as separate JSON lines, and runs non-interactively. Error messages include a stable code and remediation hint; for instance, inspecting a raw data directory returns the matching import command. Scripts or agents can therefore prepare files, enumerate candidate regions and render previews, passing the resulting coordinates directly to the viewer for manual review.

### Validation on real vendor datasets

To evaluate data preservation and out-of-core access on experimental data, we tested the importer and indexed reader on two publicly available vendor datasets.

On the Stereo-seq mouse small-intestine dataset (143,677,440 expression records, 28,343 genes and 152,744,747 total UMIs in a 7.876 GB tissue.gef file), tested on Windows 11 with an Intel Core i9-13900K (32 logical processors) without flushing the operating-system cache, import completed in 22.12 s with 399.7 MB of peak working-set memory and produced a 372.4 MB .isov file. In the viewer, the initial settled 1,000 µm view with three genes rendered in 211 ms using 342.6 MB of working-set memory. Across 48 fixed 100 µm region queries spanning six genes, every UMI total matched the direct GEF reader. The indexed iSOV reader achieved a median query time of 1.10 ms and a 95th percentile of 2.95 ms, compared with 0.46 ms and 22.88 ms for direct GEF reads; although the direct reader was faster for some sparse genes, spatial indexing substantially shortened the long tail and accelerated queries on abundant genes.

On the Xenium human lymph-node dataset (708,983 cells and 4,624 targets from the Human 5K Preview Panel), we verified import throughput and gene-total preservation (no matched region-query benchmark was run on this dataset). iSOV processed 232,650,139 source rows in 97.25 s; of these, 202,256,437 transcript rows passed the QV ≥ 20 threshold and aggregated into 202,173,739 indexed expression records across unique gene–position pairs, with all 9,412 imported gene totals matching the source table.

We also conducted basic format-compatibility checks and single-run load observations (rather than matched speed benchmarks) for existing viewers on the same vendor datasets. Xenium Explorer 4.1.1 rendered the image and cell layers of the lymph-node dataset and recognised the 4,624-gene panel, reopening a recent file from warm cache in 375 ms. StereoMap 4.3.1.499 opened the Stereo-seq tissue.gef file, displaying its interface shell in 1.334 s and the tissue heatmap and gene table by 6.334 s in a single run. Odon 0.1.5 registered the native Xenium folder but did not open the tested Zarr or OME-TIFF layers because those files lacked the multiscale or OME-plane metadata expected by its loader.

## Discussion

Two architectural choices underlie iSOV. First, decoupling platform-specific parsing from storage allows a single out-of-core viewer and command-line interface to handle both array-based and imaging-based datasets. Second, ordering records by gene and Morton tile index serves whole-slide and cellular-scale queries from a single copy of the data, keeping files compact and read paths simple. Although gene sorting and space-filling curves are standard techniques individually, combining them matches the access pattern of segmentation review, where users examine selected marker genes within local spatial windows.

The scope of the software is intentionally restricted to visual inspection. Automated quality metrics rely on explicit assumptions about cell morphology or transcriptional composition, which can break down in the same regions where segmentation itself fails. Manual inspection can draw on orthogonal visual cues that the segmentation algorithm may not have used, although it remains subjective, cannot exhaustively cover an entire chip and depends on informative marker genes. In practice, visual review is best applied as a targeted check on sampled tissue regions; random field sampling and independent review by multiple annotators are practical safeguards, although we did not evaluate specific review protocols experimentally.

Several limitations of our evaluation should be noted. The simulated tissue has regular cell geometry and a clean stain, so it does not capture the morphological variability of real tissue sections. The vendor-dataset benchmarks were conducted on a single Windows 11 workstation without flushing the operating-system file cache for the Stereo-seq query tests, and the Xenium Explorer and StereoMap timings reflect single GUI observations without process-memory instrumentation. Furthermore, we did not run a matched format-conversion benchmark for SpatialData, and Odon did not render the tested native Xenium folder. We also have not measured how accurately or rapidly users detect segmentation errors with iSOV; establishing diagnostic utility will require a blinded reader study with multiple annotators and a defined comparator.

From a software standpoint, iSOV does not store cell-by-gene matrices and is not intended to replace general analysis frameworks such as SpatialData (Marconato et al., 2025) or cloud-optimised bioimaging stores such as OME-Zarr (Moore et al., 2023); rather, its single HDF5 container (Folk et al., 2011) is geared towards local, out-of-core visual inspection. Mask-derived outlines are simplified to within 0.75 pixels, with adjacent cells sharing the same simplified boundary, and positions from imaging platforms and irregular arrays are rounded to 0.1 µm. Finally, JPEG 2000 images and three-dimensional datasets, in which vertical overlap between cells can also confound two-dimensional segmentation (Tiesmeyer et al., 2026), are not currently supported.

## Methods

### File format

iSOV is an HDF5 file (Folk et al., 2011) that uses only the built-in shuffle and deflate filters (level 4). Positions are non-negative integers on a lattice with spacing unit_um: 0.5 µm for Stereo-seq, 2 µm for Visium HD and 0.1 µm for irregular arrays and molecules. The lattice is divided into tiles of 256 × 256 units, or 1,024 × 1,024 for the 0.1 µm lattice. Each record stores its position in the tile (16 or 32 bits) and a count (8 bits) in two arrays with chunks of 65,536 records. Larger counts are split across multiple records and summed during reading. For each non-empty combination of gene and tile, an index stores the Morton code of the tile and the number of records. Outlines are polygons in micrometres, sorted by the Morton code of the tile that contains the cell centre. Images are stored as pyramids of 512 × 512 pixel chunks with an affine transform from pixels to micrometres. Where the platform lists its capture units (Visium HD and matrix-and-position folders), the file also holds the list of capture positions, each marked as inside tissue, outside tissue or unknown, allowing positions with zero detected transcripts to be distinguished from locations lacking a capture unit. Stereo-seq files contain only non-zero records and molecule tables have no capture units, so these files carry no such list. The full specification accompanies the source code.

### Import

Records are sorted externally. Up to 24 million records of 16 bytes are held in memory, sorted and written to temporary files, which are then merged. Total expression is accumulated in row bands from a temporary file. Images and masks are read in strips. The output is written under a temporary filename and renamed on completion, preventing interrupted imports from leaving partial files that appear valid. For Visium HD, stain-image registration is fitted from capture-square coordinates in the Space Ranger output. Because coordinate units in BMK S3000 position tables are not publicly documented, the importer infers the scale from the median nearest-neighbour spot distance and the nominal spot spacing (3.5 µm by default, adjustable); this calibration should be verified against vendor reference data before quantitative coordinate analyses. Xenium transcripts with a quality value below 20 are filtered out. Outlines are traced along pixel edges of label masks; each border is split at junctions where three or more regions meet, and each segment is simplified using the Douglas–Peucker algorithm (DOUGLAS & PEUCKER, 1973) at a tolerance of 0.75 pixels.

### Display

At any zoom level, the expression aggregation level is chosen so that each bin spans at least 1.5 screen pixels. Marks are sized to the capture unit or bin with a minimum radius of 2 pixels, and opacity scales with the square root of the count above a non-zero floor so that single molecules remain visible. While a tile is loading, the corresponding region of a coarser tile is displayed as a placeholder. Cell outlines are drawn once the median cell spans at least 8 pixels. The command-line renderer applies the same display rules.

### Implementation and tests

iSOV is written in Rust and requires no external runtime libraries, including HDF5. Rendering uses each operating system’s native graphics backend through wgpu. Automated tests verify tile reads at every zoom level against brute-force sums on random data and exercise the viewer end-to-end from import and gene selection through pixel-level checks of rendered frames. Vendor files for the Table 1 benchmarks were generated with h5py, pyarrow, tifffile and SciPy (Virtanen et al., 2020).

### Simulated tissue

The tissue measures 600 × 600 µm. Epithelial cells (radius 6.2–7.2 µm) lie on a jittered 15 µm grid, and one in eleven positions holds a small T cell (radius 2.6–3.1 µm) instead. T cells express *CD3D*, *CD3E*, *TRAC* and *CD247*; epithelial cells express *EPCAM*, *KRT8* and *KRT19*. Transcript positions are sampled uniformly within each cell. The supplied vendor outlines include only the epithelial cells, dilated by approximately 2 µm.

### Benchmarks

For the simulated benchmark, chips had one million cells on a jittered 10 µm grid inside an elliptical tissue and log-normal gene abundance. Peak memory is the peak memory footprint reported by /usr/bin/time on macOS, except in Fig. 3d, where it is the maximum resident set size of the Python process. Viewer times run from initialisation of the application to the first frame in which all requested tiles are present, and do not include process launch. Forty logarithmic abundance-rank targets yielded 37 unique integer ranks for Fig. 3c, and each selected gene was read in a different random window. Frame rates were measured with the 303 million record chip, three genes, the stain and the outlines, in a maximised window (canvas of 1,648 × 947 pixels) on a 1,920 × 1,080 display at 60 Hz. The viewer executed an automated camera script for 6 s in each of four phases: panning at whole-slide scale, at 1 µm per pixel and at 0.1 µm per pixel, and zooming from the whole slide to 0.1 µm per pixel and back. Inter-frame intervals were recorded continuously, and any frame exceeding 25 ms was counted as a missed refresh.

For the real-data benchmark, we used the tissue.gef Stereo-seq mouse small-intestine example and a real Xenium lymph-node example on Windows 11 with an Intel Core i9-13900K and 32 logical processors. The direct GEF baseline used the same h5py version as the iSOV reader, read the complete gene slice and then filtered coordinates. Both readers used six genes selected by abundance rank, eight deterministic 100 µm boxes, three fresh-reader repetitions and half-open bounds aligned to the native 0.5 µm grid. Import, viewer and indexed-reader measurements were recorded separately. The benchmark scripts and JSON results are included with the source code.

## Data and code availability

Source code, the format specification, simulated fixtures, benchmark scripts and machine-readable results are available at https://github.com/xuzhougeng/isov. The real-data results are in docs/paper/data/, and the main report is docs/paper/benchmark.md. The derived Atera breast-cancer crop is provided under CC BY 4.0 and identifies the 10x Genomics source dataset at https://www.10xgenomics.com/datasets/atera-wta-ff-human-breast-cancer. The full Stereo-seq and Xenium vendor example datasets used for the Windows benchmark are not redistributed in this repository and should be obtained from their respective vendor download pages. The repository does not yet have an archival DOI or a top-level license file; both should be added before the final version of the preprint.

## Acknowledgements, author contributions and competing interests

Author contributions: Zhou-Geng Xu wrote the code; Guihui Qin performed the testing; Jianing Gao provided the idea; Shipeng Guo wrote the manuscript. Acknowledgements and the disclosure of any AI-assisted writing or coding should be completed by the authors before submission. The authors declare no competing interests unless stated otherwise.

